# Galectin-1 Sustains Fibrogenic Activation and Survival in Alcohol-Activated Hepatic Stellate Cells and Is Pharmacologically Targeted by LLS30

**DOI:** 10.64898/2026.11.30.770321

**Authors:** Hsiao-Chi Wang, Ssu-Wei Hsu, Ching-Hsien Chen, Tsung-Chieh Shih

**Author notes:** Correspondence: Tsung-Chieh Shih.

## Abstract

Alcohol-associated liver disease (ALD) is characterized by persistent hepatic stellate cell (HSC) activation, extracellular matrix accumulation, and progressive fibrosis. Whether galectin-1 (Gal-1; LGALS1) represents a functional vulnerability of alcohol-activated HSCs, rather than solely a marker of fibrosis, remains incompletely defined. We examined human liver tissue, ethanol-associated HSC activation, Gal-1 loss-of-function, transcriptomic profiles, and the pharmacologic Gal-1 probe LLS30. Gal-1 immunostaining was elevated in ALD specimens (n = 19) compared with metabolic dysfunction-associated steatohepatitis (MASH; n = 5; P = 2.5 × 10^−5^) and normal liver (n = 5; P = 1.4 × 10^−4^). Ethanol exposure (25 mM, 48 h) increased Gal-1 (∼3.5-fold), α-smooth muscle actin (∼2.3-fold), and collagen I (>10-fold) in primary mouse HSCs. In independently sampled Tsukamoto-French mouse liver specimens (n = 4/group), β-actin-normalized Gal-1 and α-SMA immunoblot signals rose 36.3-fold (P = 0.0027) and 9.88-fold (P = 0.0047), respectively, after ethanol exposure. Gal-1 silencing reduced fibrogenic markers and increased caspase-3 activity. RNA sequencing after Gal-1 depletion identified 745 upregulated and 498 downregulated transcripts, with NOD-like receptor/NF-κB-related enrichment; gene-set analysis showed diminished ECM programs and elevated apoptotic programs. LLS30 reduced viability in LX-2 cells (IC_50_ = 6.9 μM) and alcohol-activated primary human HSCs (IC_50_ = 3.5 μM). At 6 μM, LLS30 reduced activated-HSC viability to ∼10-20%, while quiescent HSC viability remained >90%. Gal-1 silencing diminished the incremental LLS30 effect, supporting Gal-1-dependent pharmacology. These findings provide convergent human, cellular, and pharmacologic evidence of a Gal-1-associated activated-HSC program, while requiring independent-donor replication and in vivo intervention studies to establish causality and therapeutic efficacy.

## Introduction

Progressive liver fibrosis is a maladaptive repair response in which hepatic stellate cells (HSCs) acquire a contractile, matrix-producing phenotype and persist despite injury signals that would ordinarily resolve after tissue repair [1-4]. Alcohol-associated liver disease (ALD), which spans hepatic steatosis, alcohol-associated hepatitis and cirrhosis [5], is a particularly demanding setting for antifibrotic development. Hepatocyte oxidative metabolism of ethanol produces acetaldehyde and reactive oxygen species, while altered gut permeability and innate immune activation supply additional inflammatory signals. Together, these processes generate the microenvironment in which HSCs become activated [2,6]. Crucially, an HSC exposed to ethanol in culture is not a complete model of hepatocyte-driven ethanol metabolism; cell-autonomous results must be interpreted alongside appropriate hepatic tissue and organismal evidence.

Targeting an abundant marker of activated HSCs is not necessarily equivalent to identifying a therapeutic dependency. For translational relevance, a candidate target should be linked to disease-associated induction, demonstrate a functional contribution to the activated state, admit pharmacologic modulation, and offer a plausible cellular therapeutic window. During regression of fibrosis, activated HSCs are eliminated by apoptosis or revert to an inactivated phenotype [7-9], which makes the survival of activated HSCs a plausible point of intervention. Galectins are candidate mediators: Gal-1 and Gal-3 expression rise as HSCs transdifferentiate into myofibroblasts, and recombinant Gal-1 stimulates HSC proliferation and migration [10]. In metabolic liver injury, Gal-1 has been implicated in HSC activation through neuropilin-1-associated TGF-β and PDGF-like signaling, and loss of Gal-1 has been reported to attenuate fibrosis in an MCD-diet model [11]. Silencing of Gal-1 in HSCs from fibrotic mice has also been reported to reduce activation and proliferation and to induce apoptosis [12]. Thus, a role for Gal-1 in ALD cannot be described as unique to alcohol. The stronger, testable question is whether alcohol-associated conditions quantitatively intensify Gal-1 engagement or dependency relative to alternative profibrogenic settings. For the related Gal-3, gene disruption markedly attenuates experimental liver fibrosis [13], but the Gal-3 inhibitor belapectin, although safe, did not significantly reduce fibrosis or portal pressure versus placebo in patients with NASH cirrhosis [14], so galectin-directed antifibrotic therapy remains unproven in patients.

Human observational data are relevant to this distinction but insufficient on their own. Differences in disease stage, the distribution of activated HSCs, inflammatory activity, and cohort size can affect immunohistochemical comparisons. Our approach therefore combines a human ALD-versus-MASH (metabolic dysfunction-associated steatohepatitis, formerly NASH [15]) expression comparison with experimental assessment of Gal-1 induction and silencing. Importantly, marked expression differences are interpreted as evidence of association, not as proof of alcohol-specific dependency. The small MASH comparator cohort also limits precision and generalizability.

A second mechanistic distinction is between pathway association and pathway necessity. NF-κB and NLRP3 are established contributors to ALD pathology, especially in hepatocytes and innate immune cells [16,17]. Their relation to Gal-1 in the activated-HSC compartment is less clear. Transcriptomic shifts after Gal-1 depletion can nominate downstream signaling modules, but they do not independently establish direct regulation or the requirement for p65/NLRP3 in the phenotype. A causal pathway assignment will require orthogonal perturbation and rescue, ideally with NF-κB inhibition using an IκBα superrepressor and independent NLRP3 interventions.

Finally, pharmacologic concordance can strengthen biological inference if target engagement and specificity are independently assessed. LLS30 was developed as a Gal-1-directed small-molecule probe through combinatorial screening and optimization [18,19]. LLS30 is a benzimidazole-based allosteric Gal-1 inhibitor that decreases Gal-1 binding to partners such as Ras [19]. In MPNST models, Gal-1 knockdown and the LLS30 precursor LLS2 produced similar suppression of CXCR4 and Ras/ERK signaling and induced apoptosis [20], and LLS30 disrupted the Gal-1/Ras interaction and induced apoptosis [21]. In prostate cancer, LLS30 suppressed Gal-1-induced T-cell apoptosis and enhanced the antitumor efficacy of anti-PD-1 in vivo [22], and it restored the responsiveness of enzalutamide-resistant cells to enzalutamide [23]. Rather than claiming that in vitro cytotoxicity predicts fibrosis reversal, we tested whether LLS30 preferentially affects alcohol-activated HSCs and whether Gal-1 depletion modifies the drug response. We report the existing human tissue, primary cell, transcriptomic and compound-response evidence, explicitly distinguishing published observations from the key validation steps still needed for therapeutic translation.

## Results

### 1. Gal-1 is elevated in human ALD specimens relative to comparator liver tissues

Gal-1 immunohistochemistry was evaluated in 29 liver samples: ALD (n = 19), MASH (n = 5), and normal liver (n = 5). Two pathologists assessed staining using a 0-4 ordinal score. The ALD cohort showed stronger Gal-1 immunoreactivity than the MASH group (P = 2.5 × 10^−5^) and normal group (P = 1.4 × 10^−4^), with prominent signal in sinusoidal and portal regions (Fig. 1). Because MASH and normal cohorts each contain five specimens and fibrosis-stage matching was not established, these comparisons show relative expression within this series but do not establish ALD exclusivity, diagnostic performance, or a stronger functional requirement for Gal-1.

**Figure 1.**
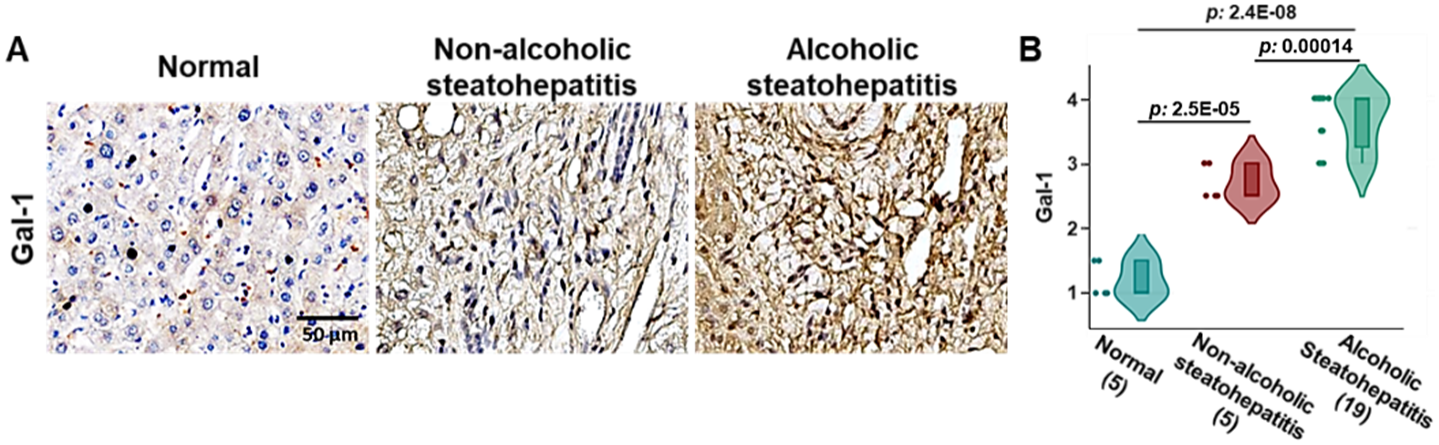
Gal-1 expression in human liver tissues. (A) Representative Gal-1 immunostaining in normal, MASH and ALD liver tissue. (B) Gal-1 expression scores from normal (n = 5), MASH (n = 5), and ALD (n = 19) samples on a 0-4 ordinal scale, assessed by two pathologists. ALD versus MASH P = 2.5 × 10^−5^; ALD versus normal P = 1.4 × 10^−4^.

### 2. Ethanol exposure is accompanied by Gal-1 induction and fibrogenic activation in primary HSCs and liver tissue

Primary mouse HSCs exposed to 25 mM ethanol for 48 h exhibited approximately 3.5-fold higher Gal-1 protein expression, 2.3-fold higher α-SMA, and >10-fold higher collagen I compared with controls (Fig. 2A). These changes were accompanied by myofibroblast-like morphological alterations and increased Gal-1 immunofluorescence (Fig. 2B), supporting an association between Gal-1 induction and ethanol-associated HSC activation. Consistent with these findings, hepatic Gal-1 and α-SMA expression were markedly elevated in ethanol-fed mice subjected to the Tsukamoto–French intragastric infusion model (Fig. 2C). Quantitative Western blot analysis of four independent mice per group demonstrated a 36.3-fold increase in Gal-1 (P = 0.0027) and a 9.88-fold increase in α-SMA (P = 0.0047) following β-actin normalization (Fig. 2D). These findings provide quantitative in vivo evidence linking Gal-1 induction with alcohol-associated fibrogenic activation, although the causal contribution of Gal-1 to liver fibrosis remains to be established.

**Figure 2.**
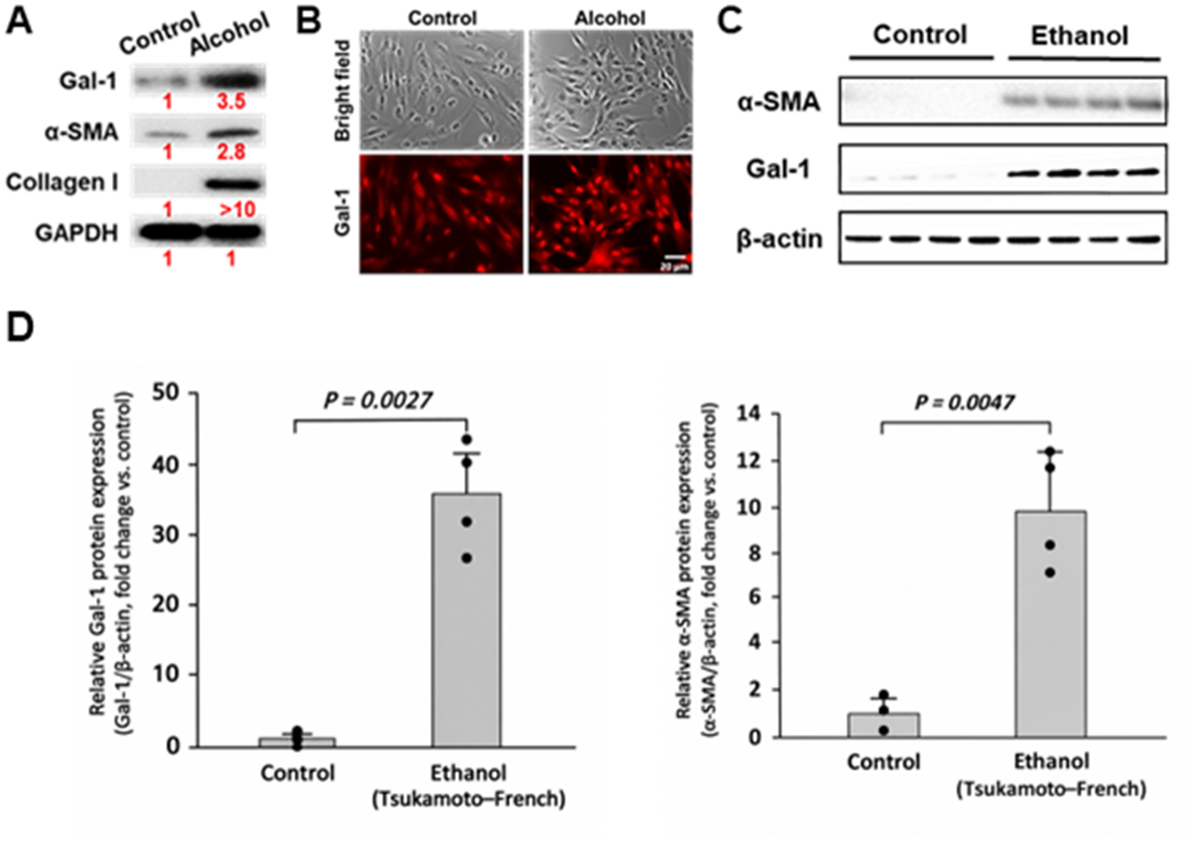
Gal-1 expression accompanies ethanol-associated hepatic stellate cell activation. (A) Western blot analysis of Gal-1, α-SMA, and collagen I in primary mouse HSCs treated with ethanol (25 mM, 48 h), showing 3.5-, 2.3-, and >10-fold increases, respectively. (B) Representative phase-contrast and Gal-1 immunofluorescence images. Scale bar, 20 μm. (C) Western blot analysis of hepatic Gal-1 and α-SMA in control and Tsukamoto–French ethanol-fed mice. (D) β-actin-normalized densitometric quantification showing 36.3-fold higher Gal-1 (P = 0.0027) and 9.88-fold higher α-SMA (P = 0.0047) in ethanol-fed mice. Each point represents an independent mouse (n = 4/group); bars indicate mean ± SD.

### 3. Gal-1 depletion compromises the activated HSC phenotype and increases apoptotic signaling

To investigate the functional role of Gal-1 in HSC activation, ethanol-activated HSCs were transfected with Gal-1-targeting siRNA (siGal-1) or control siRNA (siControl). Efficient Gal-1 knockdown was confirmed by Western blot analysis (Fig. 3A). Gal-1 silencing reduced α-SMA and collagen I mRNA expression (Fig. 3B), accompanied by decreased immunofluorescence staining of both fibrogenic markers (Fig. 3C) and diminished myofibroblast-like morphology (Fig. 3D). Furthermore, Gal-1 depletion increased caspase-3/7 activity at 12 and 24 h, indicating enhanced apoptotic signaling (Fig. 3E). Together, these findings support a functional role for Gal-1 in maintaining the fibrogenic phenotype and survival of activated HSCs.

**Figure 3.**
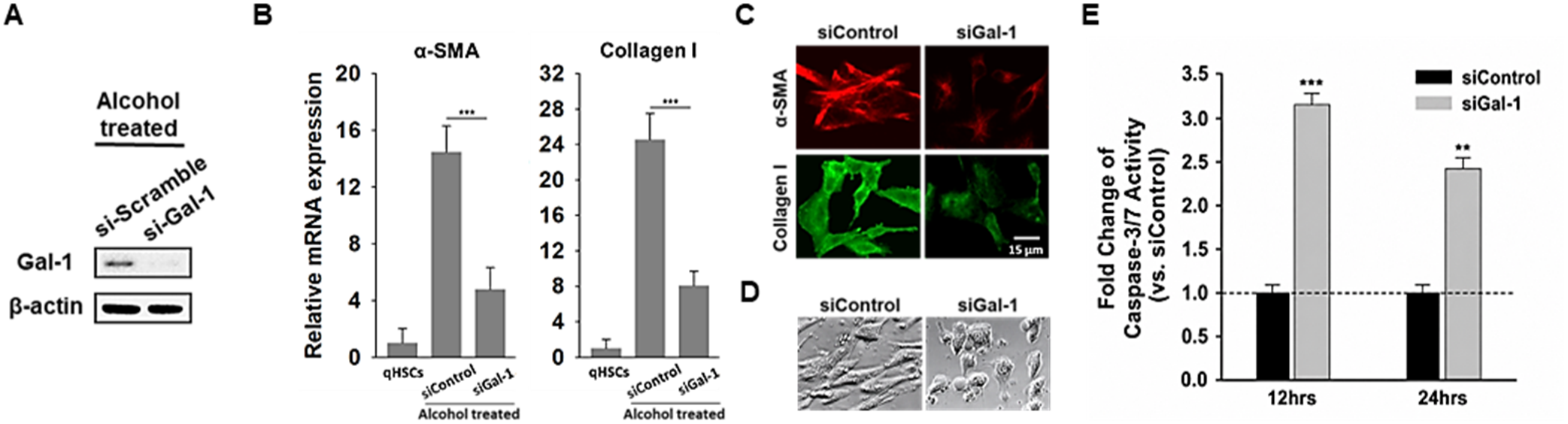
Gal-1 depletion reduces activated HSC matrix markers and promotes caspase signaling. (A) Gal-1 knockdown immunoblot. (B) α-SMA and collagen I mRNA after siControl versus siGal-1. (C) Corresponding immunofluorescence. (D) Cellular morphology. (E) Caspase-3 activity at 12 and 24 h.

### 4. Gal-1 depletion is associated with reduced matrix-related transcriptional programs and altered inflammatory pathway enrichment

RNA sequencing following Gal-1 knockdown in ethanol-activated HSCs detected 745 upregulated and 498 downregulated transcripts using thresholds of at least 1.5-fold change and nominal P < 0.05 (Fig. 4). KEGG enrichment placed NOD-like receptor signaling among the prominent pathways (reported P = 0.005), while upstream regulator enrichment ranked NF-κB1 highly (reported P = 5 × 10^−4^). These enrichment statistics are hypothesis-generating and should not be confused with validated pathway activation states or causal pathway order. Complementary gene-set enrichment analysis showed extracellular matrix organization preferentially enriched in control relative to knockdown cells (NES = 1.84; FDR q = 0.001) and apoptosis preferentially enriched after Gal-1 depletion (NES = 1.76; FDR q = 0.002) (Fig. 5). Consistency between gene-set analyses and cell-level caspase measurements strengthens the inference that Gal-1 supports an activated-HSC state. However, the analysis does not determine whether NF-κB or NLRP3 acts directly downstream of Gal-1.

**Figure 4.**
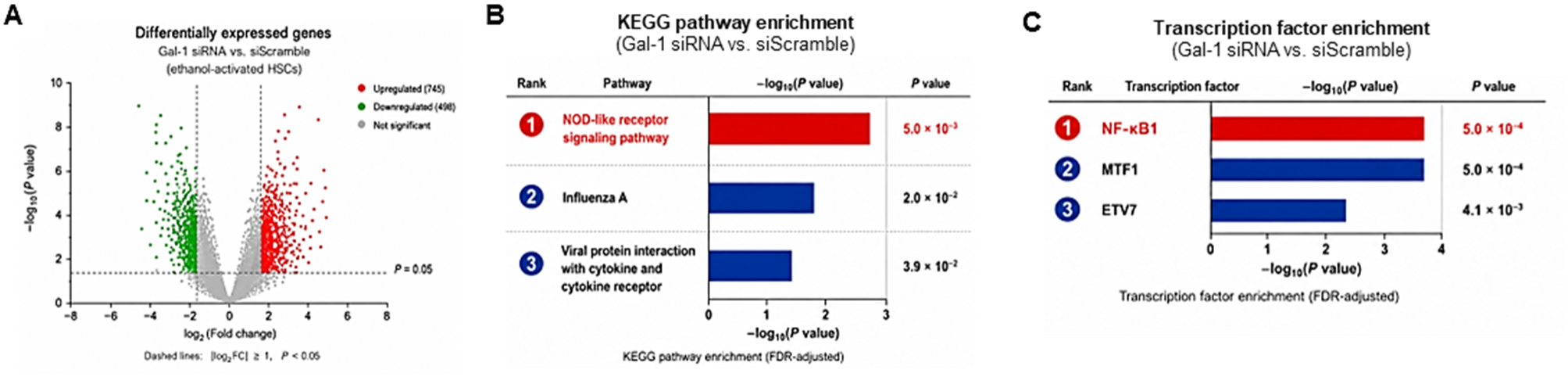
Transcriptional consequences of Gal-1 depletion. (A) Volcano plot indicating 745 upregulated and 498 downregulated transcripts at this threshold (≥1.5-fold, nominal P < 0.05). (B) KEGG pathway enrichment (NOD-like receptor P = 0.005). (C) Enriched regulator analysis (NF-κB1 P = 5 × 10^−4^).

**Figure 5.**
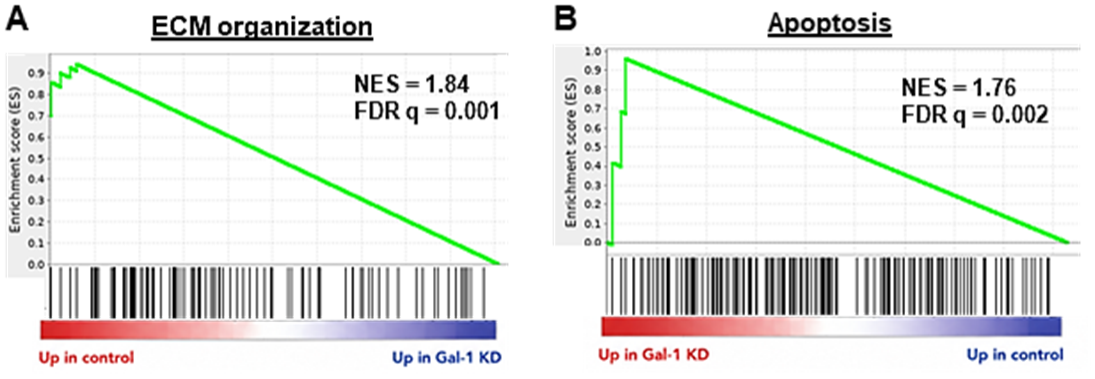
Matrix and apoptosis gene-set enrichment following Gal-1 depletion. (A) ECM organization enriched in control versus siGal-1 cells (NES = 1.84; FDR q = 0.001). (B) Apoptosis enriched in siGal-1 versus control cells (NES = 1.76; FDR q = 0.002).

### 5. LLS30 preferentially reduces viability of alcohol-activated HSCs

LLS30 produced concentration-dependent reductions in LX-2 immortalized HSC [25] viability and ethanol-activated primary human HSC viability, with reported IC_50_ values of 6.9 μM and 3.5 μM, respectively (Fig. 6). The approximately twofold difference is consistent with greater apparent sensitivity of the primary activated culture, but the comparison crosses different cell sources and should not be interpreted as a controlled activation-state effect by itself.

**Figure 6.**
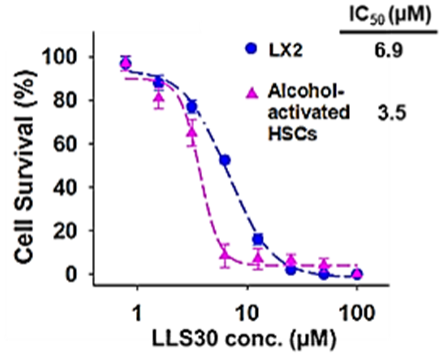
LLS30 dose-response in HSCs. Cell viability after increasing LLS30 concentrations in LX-2 cells (IC_50_ = 6.9 μM) and alcohol-activated primary human HSCs (IC_50_ = 3.5 μM).

### 6. Gal-1 depletion attenuates LLS30-associated loss of activated-HSC viability

We next compared quiescent and ethanol-activated primary human HSC preparations (25 mM ethanol, 48 h) treated with LLS30 at 6 μM (Fig. 7A-B). Under these conditions, treated activated HSCs retained approximately 10-20% of control viability, whereas quiescent HSC viability remained above 90% (reported P < 0.001). This phenotype was observed in two independent primary human HSC preparations. This contrast provides a direct activated-versus-quiescent cellular comparison not available from the cross-cell-type IC_50_ curves.

**Figure 7.**
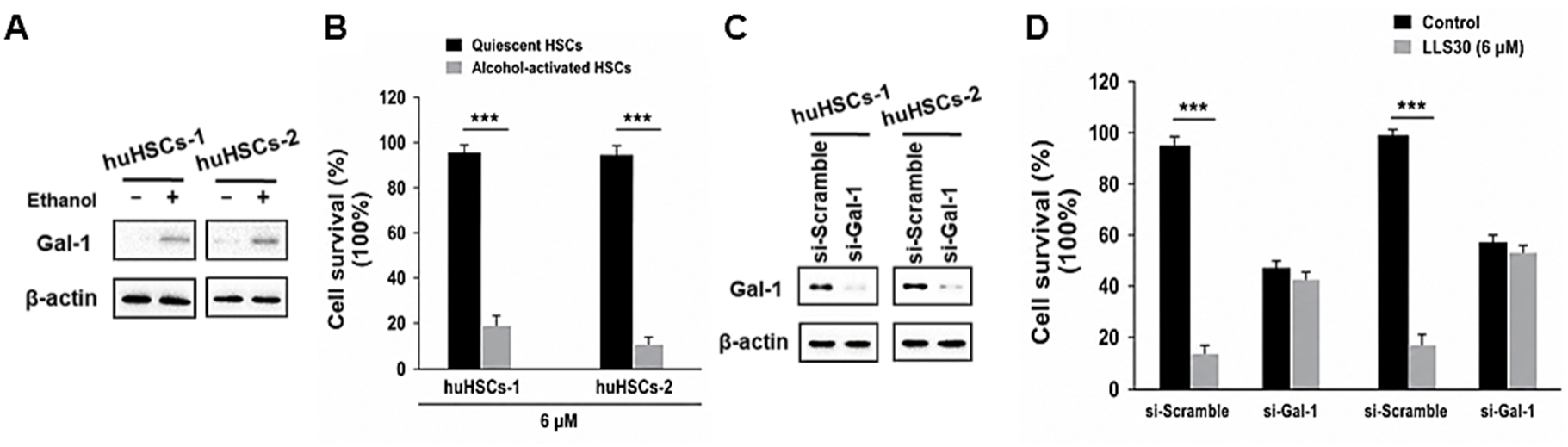
Gal-1-dependent LLS30 activity in primary human HSCs. (A) Gal-1 immunoblots in quiescent and ethanol-activated HSCs (25 mM, 48 h). (B) Cell viability after LLS30 at 6 μM: ethanol-activated HSCs approximately 10-20% of control, quiescent HSCs >90% (P < 0.001). (C) Immunoblot confirmation of siGal-1 in activated HSCs. (D) Drug-by-knockdown viability comparison: Gal-1 depletion ∼45-50% of control, LLS30 after knockdown ∼50-55%, no significant additional reduction (P > 0.05); scrambled controls show significant drug response (P < 0.001). Two primary human HSC preparations were used for the activation-state study.

In ethanol-activated HSCs, siRNA-mediated Gal-1 knockdown was confirmed by immunoblotting (Fig. 7C). Gal-1 depletion alone reduced viability to approximately 45-50% of control. Adding LLS30 to Gal-1-depleted cultures did not produce a further detectable viability decrease: values remained approximately 50-55% with or without the compound (reported P > 0.05), whereas robust LLS30-associated loss was observed in scrambled-siRNA controls (reported P < 0.001) (Fig. 7D). The interaction is consistent with Gal-1-dependent pharmacologic activity. Because knockdown itself lowers cell survival, the absence of an additive effect may partly reflect a floor effect or altered cell state; genetic restoration of Gal-1 expression and orthogonal target-engagement experiments would further distinguish target dependence from these alternatives.

## Discussion

The central biological insight is not that Gal-1 is present in injured liver, but that the activated HSC state appears to rely on Gal-1 for maintenance of matrix expression and cellular viability. Three orthogonal evidence classes support that interpretation: human ALD tissue enrichment, functionally relevant loss-of-function phenotypes, and preferential pharmacologic sensitivity of activated HSC cultures. The animal immunoblot comparison provides a quantitatively replicated bridge between the cell findings and a chronic ethanol-exposure setting, without being mistaken for an efficacy experiment. This interpretation is concordant with earlier reports that Gal-1 promotes HSC proliferation, migration and activation [10,11] and that Gal-1 silencing induces apoptosis in HSCs from fibrotic mice [12], while adding ethanol-conditioned, human-cell and pharmacologic data.

The human disease comparison raises the possibility of stronger Gal-1 pathway engagement during alcohol-associated injury, but a disease-specific dependency claim is premature. Prior metabolic liver fibrosis studies implicate Gal-1 [11], and the MASH comparison has only five samples. Ethanol-related injury includes acetaldehyde formation in hepatocytes and inflammatory signals from other cellular compartments; these are not recapitulated by direct ethanol treatment of isolated HSCs. A rigorous specificity analysis would compare ethanol- and lipotoxicity-conditioned cells within the same donor, measure matched activation levels and use an interaction model to test whether the Gal-1 knockdown effect differs by stimulus. Histology comparisons should additionally account for fibrosis stage and use appropriate staining controls.

The quantitative animal results are notable: 36.3-fold Gal-1 and 9.88-fold α-SMA increases in ethanol-exposed liver samples, based on four independent mice per group. Reporting this biological replication and β-actin-normalized densitometry addresses the ambiguity inherent in displaying representative bands alone. Nevertheless, whole-liver signals might reflect altered cell composition, expression per cell, or both. Definitive in vivo target validation would require Gal-1 genetic intervention and independent collagen-sensitive endpoints, such as hydroxyproline and Sirius Red morphometry, not only α-SMA expression. The limited clinical effect of the Gal-3 inhibitor belapectin in NASH cirrhosis [14] is a reminder that galectin-directed antifibrotic activity must be demonstrated in disease-relevant in vivo models before therapeutic claims are made.

Transcriptomic data refine the biological model by placing extracellular matrix organization and apoptosis among the strongest contrasting programs and nominating NF-κB/NLRP3-related networks. This convergence is valuable, but pathway-enrichment P values are not causal tests. Necessity and sufficiency would require interventions targeting RELA/p65 or NLRP3, appropriate rescue, and ideally an IκBα superrepressor, with assessment of matrix markers independent of effects on cell number. Those investigations are prospective and are not claimed as completed findings here.

LLS30 provides an independent pharmacologic dimension. Its IC_50_ of 3.5 μM in ethanol-activated primary human HSCs versus 6.9 μM in LX-2 cells establishes measurable activity in the relevant primary-cell context. More importantly, 6 μM LLS30 preferentially reduced viability in activated rather than quiescent HSC cultures, with attenuated additional drug response after Gal-1 depletion. This combination supports functional target involvement but should not be overstated as proof of complete molecular selectivity or an in vivo therapeutic window. The effect of Gal-1 knockdown on baseline viability must be accounted for in interpreting genetic-drug epistasis; binding, rescue and proteome-scale off-target profiling are complementary, not interchangeable, tests. The concordance between LLS30 and Gal-1 knockdown phenotypes parallels observations in MPNST and prostate cancer models [20-23], but those data come from tumor cells, so target engagement in HSCs still needs direct confirmation.

Experimental replication is a major limitation of the current work. The early primary-HSC knockdown pilot used one human donor with technical triplicates, while a later LLS30 viability comparison was performed in two independent primary HSC preparations. These details are made explicit because independent donors, not technical wells, are the generalizable unit for human primary-cell inference. The manuscript therefore frames the findings as convergent preliminary target-validation evidence rather than definitive proof of antifibrotic efficacy.

In summary, Gal-1 expression tracks with alcohol-associated liver injury, its depletion compromises an activated-HSC-associated survival and extracellular matrix program, and the small molecule LLS30 elicits an activation-state-preferential cellular response that is attenuated by Gal-1 knockdown. These observations nominate Gal-1 as a candidate pharmacologic vulnerability in ALD and justify mechanistic, independent-donor, and organism-level validation.

## Materials and Methods

### Human liver specimens and immunohistochemistry

Formalin-fixed, paraffin-embedded human liver sections from ALD (n = 19), MASH (n = 5) and normal liver (n = 5) specimens were analyzed. Sections were deparaffinized in two changes of xylene and rehydrated through 100%, 95% and 80% ethanol (5 min each) and PBS. Antigen retrieval was performed in 10 mM sodium citrate buffer (pH 6.0) at 95-100 °C for 20 min. After cooling to room temperature, endogenous peroxidase was blocked with 1% H_2_O_2_ and nonspecific binding with Power Block (BioGenex) for 5 min each. Sections were incubated overnight with a rabbit anti-Gal-1 antibody (Abcam), followed by a biotin-conjugated goat anti-rabbit IgG secondary antibody and streptavidin-conjugated horseradish peroxidase (BioGenex; 20 min at room temperature). Signal was developed with 3,3’-diaminobenzidine (DAB; BioGenex) and nuclei were counterstained with hematoxylin (Cell Signaling Technology). Gal-1 expression was scored visually and independently by two pathologists on a 0-4 scale (0, negative; 1, low; 2, moderate; 3, high; 4, very high intensity).

### Cell culture and ethanol-induced activation of HSCs

LX-2 cells, an immortalized human HSC line that retains key features of activated HSCs [25,26], were maintained in DMEM supplemented with 10% fetal bovine serum and 1% penicillin/streptomycin at 37 °C in 5% CO2. Primary human HSCs (ScienCell) and primary mouse HSCs were cultured using Stellate Cell Medium (SteCM, Cat. #5301). Cultures were tested for mycoplasma contamination monthly, and experiments were performed with cells below passage 20. To model ethanol-associated activation, HSCs were exposed to 25 mM ethanol for 48 h, and control cultures received medium alone.

### Chronic ethanol feeding and mouse liver analysis

Chronic ethanol exposure was modeled with the Tsukamoto-French intragastric infusion model [24,27], in which ethanol is delivered continuously with a high-fat liquid diet through an implanted gastric cannula and control animals receive an isocaloric diet without ethanol. Livers from ethanol-fed and control mice (n = 4 biological replicates per group) were collected, homogenized in RIPA buffer and analyzed by immunoblotting for Gal-1, α-SMA and β-actin.

### Immunoblotting

Cells or liver tissue were lysed on ice for 20 min in RIPA buffer (50 mM Tris-HCl pH 7.5, 0.5% sodium deoxycholate, 1% NP-40, 0.1% SDS, 150 mM NaCl, 2 mM EDTA, 50 mM NaF, 1 mM dithiothreitol, aprotinin and leupeptin). Lysates were cleared by centrifugation at 12,000 × g for 20 min at 4 °C, and protein concentration was determined by bicinchoninic acid assay. Equal amounts of protein (20 μg) were boiled in 2× Laemmli sample buffer, separated on 12% SDS-PAGE gels and transferred to polyvinylidene difluoride membranes (Bio-Rad). Membranes were blocked with nonfat dried milk in Tris-buffered saline, incubated with primary antibodies overnight at 4 °C, washed in TBS-T, and incubated with HRP-conjugated anti-rabbit or anti-mouse secondary antibodies (Cell Signaling Technology). Signal was detected by enhanced chemiluminescence (Amersham) with a CCD camera system (Bio-Rad). Band intensities were quantified with ImageJ and normalized to β-actin (Cell Signaling Technology).

### Gal-1 knockdown, gene expression, immunofluorescence and apoptosis assays

Activated HSCs seeded in 6-well plates were transfected with negative-control siRNA or a pool of two siRNAs targeting LGALS1 (HSS106025, Invitrogen; s194592, Ambion) using Lipofectamine 2000 (Life Technologies) according to the manufacturer’s instructions [19,20]. Knockdown was verified by immunoblotting. For quantitative RT-PCR, total RNA was reverse transcribed and α-SMA (ACTA2) and collagen I transcripts were quantified relative to a reference gene. For immunofluorescence, cells were fixed in 4% paraformaldehyde, permeabilized and blocked with 0.5% Triton X-100 and 5% BSA, incubated with primary antibodies overnight at 4 °C, and then with fluorophore-conjugated secondary antibodies for 1 h at room temperature. Nuclei were stained with DAPI, and cells were imaged on a Zeiss confocal microscope. Cell morphology was documented by light microscopy. Caspase-3 activity was measured 12 and 24 h after treatment with a luminescent Caspase-Glo 3/7 assay (Promega) and reported as relative luminescence units.

### LLS30 and cell viability assays

LLS30 was synthesized by solid-phase chemistry on Fmoc-protected Rink amide MBHA resin, cleaved from the resin and purified by reverse-phase high-performance liquid chromatography, as described previously [19]. Stock solutions (10 mM) were prepared in 100% DMSO, diluted 1:100 in culture medium to give a 100 μM working solution in 1% DMSO, and serially diluted two-fold in medium. For concentration-response experiments, LX-2 cells and ethanol-activated primary human HSCs were seeded in 96-well plates (5 × 10^3^ cells per well), allowed to attach for 24 h, and treated with LLS30 for 72 h; viability was measured by MTT assay. IC_50_ values were obtained by nonlinear regression of the concentration-response data. For the activation-state comparison, quiescent and ethanol-activated (25 mM, 48 h) primary human HSCs were treated with 6 μM LLS30, and viability was expressed relative to vehicle-treated cells. For the genetic dependency experiment, ethanol-activated HSCs were transfected with Gal-1 or scrambled siRNA and then challenged with 6 μM LLS30, and viability was expressed relative to vehicle-treated scrambled-siRNA controls.

### RNA sequencing and bioinformatic analysis

Total RNA was extracted from siGal-1-treated and control activated HSCs using the PureLink RNA Mini Kit (Invitrogen), and RNA quality was assessed on an Agilent 2100 Bioanalyzer. mRNA sequencing libraries were prepared and sequenced in paired-end format on an Illumina HiSeq 4000 system, as in our previous transcriptome studies [20-23]. Raw counts were normalized for sequencing depth and library size with DESeq2 [28].

Differentially expressed genes were defined by a fold change of at least 1.5 and a nominal P value below 0.05, and volcano plots were generated in SigmaPlot (version 14.0). Pathway enrichment was performed with the Enrichr web server [29] using gene symbols. Gene set enrichment analysis (GSEA) [30] was run in the Java desktop application in pre-ranked mode with default settings, with genes ranked by shrunken limma log_2_ fold change; enrichment is reported as normalized enrichment score (NES) and false discovery rate (FDR) q value.

### Statistical analysis

Cell-based experiments were performed in triplicate wells in at least two independent experiments unless stated otherwise. The primary human HSC Gal-1 knockdown pilot used cells from a single donor with technical triplicates, and the LLS30 activation-state comparison used two independent primary human HSC preparations; technical wells were not treated as independent donors. Mouse liver analyses used four biological replicates per group, and human liver immunohistochemistry used 19 ALD, 5 MASH and 5 normal specimens. Data are presented as mean ± SD. Two-group comparisons used a two-tailed Student’s t-test, and P < 0.05 was considered statistically significant (* P < 0.05, ** P < 0.01, *** P < 0.001). RNA-seq differential expression used nominal P values, whereas GSEA results are reported with FDR q values.

## Data and materials availability

Materials and data are available to qualified researchers on reasonable request under a material transfer agreement.

